# Anatomy of a voice: Using domain knowledge to build fully explainable lightweight AIID classifiers

**DOI:** 10.64898/2026.12.18.775085

**Authors:** Bernd Meyer

## Abstract

Passive acoustic monitoring (PAM) is firmly established in conservation management and ecology as an effective non-invasive technique for wildlife monitoring, and it is widely used in combination with AI for automatic evaluation. The majority of this work so-far has been focused on species-level recognition. However, many important tasks require population level data, such as abundance and density estimates, and this cannot be generated from species-level recognition. Therefore, the automated acoustic identification of individuals (AIID) within a species has recently attracted increasing attention. Progress with AI for AIID is unfortunately relatively slow, owing in large parts to the fact that the most widely used class of AI methods (deep learning) requires large amounts of training data, which is extremely hard to obtain for individual animals, in particular with non-invasive procedures. A separate, second drawback of these methods is that they operate as black-boxes. Even when they recognise individuals correctly, they offer no insights into the characteristics of vocal individuality. Here we show how human-in-the-loop xAI (explainable AI) in combination with broad-sketch domain knowledge of animal vocalisations in general can be used to generate detailed knowledge about vocal individuality in a specific target species, and how this can subsequently be exploited to build AIID classifiers that work with very small amounts of training data, outperforming deep learning in the low data regime. As these embedders enable re-identification without any training for new individuals, they provide a viable foundation for completely non-invasive capture-recapture.

## 1 Introduction

### 1.1 From species recognition to individual identification

Passive acoustic monitoring (PAM) is firmly established in conservation management and ecology as an effective non-invasive technique for wildlife monitoring. While the traditional manual evaluation of PAM recordings has been highly labour intensive, the advent of AI-driven automatic evaluation has substantially reduced the manual effort required and has underpinned the widespread and rapid adoption of PAM.

The majority of work so-far has been focused on species-level recognition, and this has proven highly valuable for biodiversity assessments, habitat surveys and tracking broad trends (Knight et al., 2024; Tuia et al., 2022).

However, many important tasks require population level data, such as abundance and density estimates, or range and movement tracking, and this cannot be obtained from species-level recognition. It is for these reasons that the automated acoustic identification of individuals within a species has recently attracted increasing attention (Huang et al., 2025; Jorge et al., 2027; Knight et al., 2024; Linhart et al., 2022). A recent survey on “The potential of AI to revolutionise conservation” (Reynolds et al., 2025) has indeed singled out AIID (“Acoustic Individual ID”) as a core area expected to make substantial impact.

Distinctive acoustic signatures have been documented in a broad range of species for many years and such signatures have enabled researchers more recently to demonstrate the possibility of automated AIID across a variety of taxa (see Section2 for a summary). The resulting individual-level recognition methods allow PAM to be used as a non-invasive replacement of traditional capture-recapture methods (Borchers and Efford, 2008; Tourani, 2022) and can even go beyond this: for example, a more fine-grained extension to different call types can underpin the analysis of health and behaviour (Knight et al., 2024).

### 1.2 The challenges of building AIID recognisers

While the possibility of AI-enabled AIID has been clearly demonstrated, the number and size of these studies has been limited and the technology is, in contrast to species level recognition, arguably still in its infancy. A key factor that limits progress is the availability of sufficient training data (MacIsaac et al., 2024; Sharma et al., 2022; Stowell, 2022). Deep learning methods can solve surprisingly complex tasks across a broad range of domains without any a-priori domain knowledge but must rely on vast amounts of training data to do so. Unfortunately, training data are generally scarce in bioacoustics, and the difficulty of obtaining them is increased manifold in the case of AIID. Not only is capturing distinct vocalisations from a sufficient number of individuals challenging in the first place, this must also be done for each individual across different sessions and locations in order to avoid session-based confounders (Stowell et al., 2019).^1^ Hence, reducing the reliance on large data sets, which is generally important for bioacoustics, becomes imperative for AIID.

Arguably, the most widely used approach in bioacoustic practice is to fully rely on transfer learning from so-called foundation models, such as BirdNet (Kahl et al., 2021) or Perch (Ghani et al., 2023), that have been extensively pre-trained for species-level recognition. Various projects, including our own (Huang et al., 2025), have shown that it is possible to achieve AIID in this way, but it is far from clear whether this is the best or even a good approach. Conceptual reasons speak against this assumption.

A classification task can be divided into two main stages: (1) feature extraction, which maps the audio input into an abstract embedding space (e.g. for BirdNet typically a vector in ℝ^1024^), and (2) classification in the resulting embedding space. Foundation models are almost always used by leaving their pre-trained embedder frozen and training only a new classifier with this embedding space as input (Figure 1).

**Figure 1:**
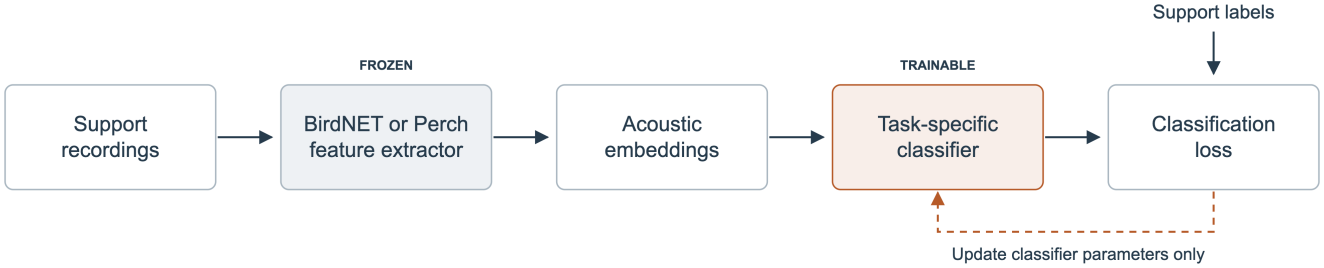
Transfer learning with a bioacoustic foundation model: The classifier is retrained with a frozen embedder.

Conceptually, an ideal embedder trained exclusively for species recognition should project all individuals of the same species to a single point in the embedding space so that they become indistinguishable. In reality this is not the case and the embedder projects them into a (not necessarily contiguous) small region of the embedding space. It stands to reason that it is this residual variation that an individual-level classifier can exploit. Conceptually, an ideal embedder for individual-level recognition should do the exact opposite—it should use the full embedding space to spread out the vocalisations of different individuals while ignoring all features that are not relevant for differentiation within this species. Relying on a species-level embedder to build an AIID recogniser thus comes with the risk of significantly limiting its potential performance.

The second approach to alleviate the need for large amounts of training data is to incorporate domain knowledge. In other words, to step away from letting the AI learn “blindly” and instead to guide it with domain knowledge about what distinguishes individual vocalisations. By surfacing the distinguishing features directly in the input representation, the recogniser is absolved from treating feature learning and feature classification as a complex interlinked task and only needs to master the significantly simpler task of classifying known features.

This can also help to achieve sufficient generalisation: AIID usually has to handle out-of-distribution (OOD) classification (Huang et al., 2025). Most populations of practical interest are open and training data can always only come from a very small subset of the population so that we need zero-shot OOD re-identification to achieve non-invasive capture-recapture. Recognising that an individual is new is comparatively easy, but re-identifying OOD individuals, is considerably more difficult (Huang et al., 2025). Species-specific features can enable us to achieve this, as we will show.

There are two paths for gaining the required knowledge on vocal individuality: Firstly, there has been considerable interest in acoustic properties of animal vocalisations and vocal individuality long before the advent of AI and this literature can provide useful guidance. Secondly, we can try to use AI in a human-in-the-loop approach to derive these features from data using eXplainable AI techniques.

This present paper compares these two approaches in a case study of AIID for the little owl *Athene noctua*.

It exemplifies the process required and demonstrates that the integration of domain knowledge enables us to perform zero-shot re-identification of individual little owls, i.e. to dispense with learning and thus with training data altogether.

The remainder of the paper is structured as follows: Section 2 reviews related work in biology and AI. Section 3 details our data sets and experimental approach. Section 4.1 shows how techniques from explainable AI can be used in a human-in-the-loop approach to obtain some insights into relevant acoustic features and demonstrates the limits of these xAI techniques. Section 4.2 to Section 4.4 show how the insights gained in combination with known principles of animal vocalisations can be used to build a high-performing bespoke recogniser for little owls and analyse its performance. Section 4.4.1 demonstrates that it has the potential to generalise to other species. Section 4.4.2 investigates whether a model trained from scratch could, in principle, learn the same features without human intervention given sufficient training data. Finally, Section 5 demonstrates how this embedder can be used for zero-shot re-identification as the basis of completely non-invasive capture-recapture. Section 6 concludes with a discussion.

## 2 Background and related work

### 2.1 Vocal Individuality

Across taxa, Carlson et al. (2020) review individual vocal recognition in mammals and birds and identify temporal stability, specificity and taxonomic bias as the main weaknesses of current research.

It is important to distinguish individual acoustic identity types that appear to have a social function from those where this does not seem to be the case. The latter may just be a by-product of the biophysics of sound production, including the anatomy of the voice apparatus. While the former type should be shaped by evolutionary pressure into a clear and reliable signal, this may not be the case for the latter type. The reliability of such a signal may be lower and may decrease in larger groups (Linhart et al., 2022) because the space of acoustic variability saturates.

#### Mammals

One of the best investigated taxonomic groups in bioacoustics are bats, for who acoustic individuality has been observed in social calls and even in echolocation calls. Although echolocation calls serve orientation and foraging, they carry information about the caller (Kazial et al., 2001; Masters et al., 1995). That bats process this information and react to it has been shown for lesser bulldog bats (*Noctilio albiventris*) (Voigt-Heucke et al., 2010), little brown bats (*Myotis lucifugus*) (Kazial et al., 2008), greater horseshoe bats (*Rhinolophus ferrumequinum*) (Tan et al., 2022b), greater mouse-eared bats (*Myotis myotis*) (Yovel et al., 2009), and Asian particolored bats (*Vespertilio sinensis*), where recognition between mothers (by echolocation call) and pups (by isolation call) is mututal (Tan et al., 2022a).

In social calls among adults, individuality has been found in little brown bats (*Myotis lucifugus*) (Melendez and Feng, 2010) and greater false vampire bats (*Megaderma lyra*) (Kastein et al., 2013). Pup isolation calls have been shown to carry individual identity in the Mexican free-tailed bat (*Tadarida brasiliensis mexicana*) (Gelfand and McCracken, 1986). For greater spear-nosed bats (*Phyllostomus hastatus*) and Asian particolored bats (*Vespertilio sinensis*), it has additionally been shown that mothers recognise their pups’ calls (Bohn et al., 2007; Tan et al., 2022a).

Isolation calls of some marine animals likewise encode individual identity, for example in Antillean manatees (*Trichechus manatus manatus*) (Sousa-Lima et al., 2008). In other marine mammals, bottlenose dolphins’ whistles (*Tursiops truncatus*) carry reliable individual identity in their frequency-contour (Parsons code) (Kershenbaum et al., 2013).

Among canids, wild eastern wolves (*Canis lupus lycaon*) can be identified with high accuracy from both solo howls and chorus howls (Root-Gutteridge et al., 2014), and so can be Arctic, Eurasian and Northwestern wolves (Larsen et al., 2022). In dingoes (*Canis dingo*), both the bark and the howl segment are individually distinctive (Déaux et al., 2016).

Interestingly, identity can also encode the receiver of a call. Wild African savannah elephants (*Loxodonta africana*) address one another with calls specific to the receiving individual and respond more strongly to playbacks of calls addressed to them, suggesting name-like labels that do not imitate the receiver’s own calls (Pardo et al., 2024).

#### Birds

One of the groups best known for acoustic individuality are penguins. Nestless king penguins (*Aptenodytes patagonicus*), for example, rely on acoustic signatures to find their mates in the colony (Lengagne et al., 1999) and little penguin chicks (*Eudyptula minor*) show heart-rate responses to their their parents’ (Fadely, 1991) and sibblings’ calls (Nakagawa et al., 2001) indicating they recognise them. Call structure is particularly well-investigated in emperor penguins (*Aptenodytes forsteri*). It is highly individual in syllable number and duration, fundamental frequency and the period of a two-voice beat, which together allows call to be assigned to a unique bird (Robisson et al., 1993).

Acoustic identity has also been found in other birds. Zebra finches (*Taeniopygia guttata*) carry a distinct individual signature in each call type, strongest in contact calls and weakest in aggressive calls, and can learn the signatures across the whole repertoire (Elie and Theunissen, 2018). Human observers were able to discriminate individual barred owls (*Strix varia*) from spectrograms and auditory cues with 100% accuracy for a single year’s calls and with 38–87% for the following year’s (Freeman, 2000). In parrots, the calls of wild palm cockatoos (*Probosciger aterrimus*) were individually distinctive, but their structure did not appear stable between years (Zdenek et al., 2018).

One of the strongest examples of stable individual acoustic signatures in birds are yellowhammers (*Emberiza citrinella*), whose song elements are highly stable across the population over almost two decades, consistent with the assumption of cultural transmission (Hansen, 1999).

In migrating American redstarts (*Setophaga ruticilla*) flight calls have been found to be are more similar within than between individuals, the first such evidence for a migratory songbird (Griffiths et al., 2016).

Acoustic individuality for further species has been established in recent studies focussed on automatic identification.

### 2.2 Automated acoustic individual identification

A recent survey by Knight et al. (2024) argues that, although many taxa have individual acoustic signatures, current automated acoustic individual identification methods do not suit many applications well and thus their use remains uncommon. They emphasise that specifically deep learning is limited by the availability of training data and recommend developing case studies with easy taxa at small scales first.

Stowell et al. (2019) laid out important considerations for the validity of AIID datasets showing that recording-condition confounds can inflate reported accuracy unless they are controlled through data manipulations. Their AIID dataset remains one of the few benchmarks that explicitly controls for this.

Early AIID work commonly used Gaussian mixture models and (hidden) Markov models. Examples include Brown et al. (2010), which used these to classify calls for northern resident killer whales (*Orcinus orca*), and Prat et al. (2016), which analysed almost 15,000 vocalisations recorded around the clock from captive Egyptian fruit bats to show that these can identify the emitter and even the addressee of a call.

Where no labels are available, unsupervised clustering, based on Gaussian mixture models or other methods, is a frequently used method. For example, Clink and Klinck (2021) used affinity propagation to distinguish individual female Bornean gibbons from their calls without labelled training data.

More recently, the focus for AIID methods has shifted from Gaussian mixture models and Markov models to deep learning.

Martin et al. (2022) used deep networks to identify individual captive rooks (*Corvus frugilegus*) regardless of the type of vocalisation produced.

Li et al. (2026) used a CNN to identify 34 greater leaf-nosed bat individuals (*Hipposideros armiger*) from 17,584 echolocation calls with 84% accuracy for single calls and 91% for call sequences and found signatures that persisted over three months, with temporal patterning adding to accuracy.

Gallego et al. (2026) combined LSTMs with BirdNET CNN embeddings to identify 352 individuals of seven species with 93.9–98.3% accuracy, gaining most for long, structured vocalisations such as those of the great tit and great spotted kiwi.

Huang et al. (2025) extended individual recognition with deep networks to open populations, showing that classifiers built on feature extractors pre-trained for species classification can also detect and distinguish individuals absent from the training set. They demonstrate case studies with red-tailed black cockatoos (*Calyptorhynchus banksii graptogyne*) and little penguins (*Eudyptula minor*) as well as with little owls, chiffchaffs and tree pipits, three species that had previously been analysed with non-deep learning methods by Stowell et al. (2019).

Despite the prevailing focus on deep learning and specifically CNNs, it is important to note that much simpler machine learning methods, such as support vector machines, random forests, or linear discriminant analysis remain highly relevant and can exhibit competitive performance, as recent work demonstrates (Huang, 2026; Jorge et al., 2027).

## 3 Methods

### 3.1 Datasets

We used three datasets from open and unconstrained wildlife populations (Table 1).^2^ These datasets were selected because they were specifically compiled by Stowell et al. (2018) to test persistent genuine acoustic individuality across years avoiding session confounders.

**Table 1.** Summary of audio data.

|  |  | TSN | # individuals | # vocalisations | Zenodo ID |
|---|---|---|---|---|---|
| Little owl | *Athene noctua* | 555471 | 16 | 952 | 1413495 |
| Tree pipit | *Anthus trivialis* | 178500 | 10 | 1364 | 1413495 |
| Chiffchaff | *Phylloscopus collybita* | 562129 | 13 | 6238 | 1413495 |

We focus the case study on the little owl dataset and use the tree pipit and chiffchaff data only to test transfer of the method to other species. As an example of the little owl data, Figure 2 shows representative log-mel spectrograms for three different individuals. Visual inspection confirms that these individuals should be distinguishable and it would be expected that a CNN could learn such features given sufficient data.

**Figure 2:**
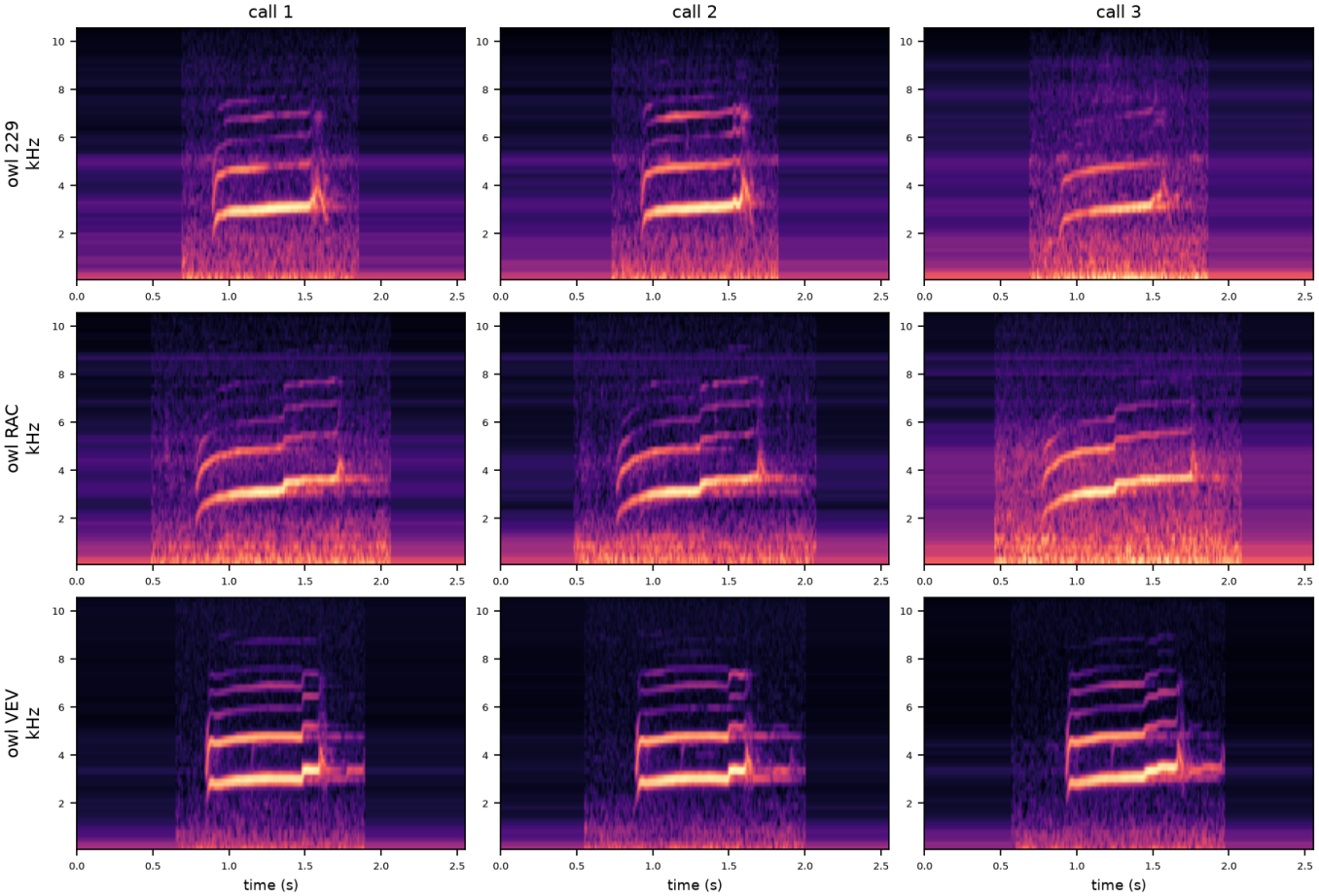
Log-mel spectrograms for three different owl individuals, three representative calls per individual. The salient visual differences include: Owl-229: rising band and end-hook, shorter calls; Owl-RAC: ascending staircase, longer calls; Owl-VEV: flat plateau stairs combined with stronger harmonics.

#### 3.1.1 Little owls

This dataset comprises little owls recorded from sunset until midnight between March and April of 2013—2014 in two Central European farmland areas approximately 800 km apart. The territorial calls were focally recorded for up to 3 min after a short playback provocation (1 min) from a maximum of 50 m. Statistical analyses comparing the spectral features and frequency modulation of their calls found no significant differences between these two populations (Linhart and Šálek, 2017), resulting in the authors pooling data from both populations for all subsequent analyses. As such, different accents are not expected. Individual labels were inferred through a combination of territory location and call frequency modulation patterns unique to an individual. For full details, see Stowell et al. (2019) and Linhart and Šálek (2017).

#### 3.1.3 Tree pipits

This dataset comprises songs of tree pipit males that were recorded throughout the entire day from mid-April to mid-July between 2011 and 2013 in the Czech Republic. Only spontaneously singing males were recorded. Due to the small geographical area of the data collection site, geographical accents within the population are not expected. Individual labels were obtained in parts using the individuals’ colour rings and in others the unique song structures. For full details, see Stowell et al. (2019) and Petrusková et al. (2016).

#### 3.1.3 Chiffchaffs

This dataset comprises songs of chiffchaff males recorded between 2008 and 2011 in the Czech Republic. Only spontaneously singing males were recorded from within about 5–15 m distance. Note that the syllable repertoires of males are reported to differ almost completely between two years (Průchová et al., 2017; Ptacek et al., 2016). Due to the small geographical area of the data collection site, geographical accents within the population are not expected. Individual labels were obtained based on individuals’ colour rings. For full details, see Stowell et al. (2019) and Průchová et al. (2017).

### 3.2 Audio conversion

Audio was sampled at 22.05 kHz audio, amplitude normalised, and converted into a spectrogram with scipy 1.18.1 using a 64-band mel filterbank (50-11025 Hz, log power) and STFT parameters n_fft 1024, hann win 551, hop 220 = 10 ms/frame. The 256-frame (2.56 s) window is centred on the highest-energy region of the clip and per-clip standardised (z-score).

### 3.3 CNN architectures and training

#### 3.3.1 Feature Embedder

Where we use a CNN as a feature embedder it consists of four sequential blocks. Each block is structured as Conv2d(3×3, pad 1) → BatchNorm2d → ReLU → Conv2d(3×3, pad 1) → BatchNorm2d → ReLU → MaxPool2d. Two 3×3 convolutions (stride 1, padding 1) are spatially size-preserving and each is followed by batch-norm and ReLU. Finally, a 2×2 max-pool halves both axes. This block is repeated four times and feeds into the classification head, a standard fully-connected net with two linear layers.

A fully detailed specification is given in Appendix A.

#### 3.3.2 Time and spectrum-collapsed CNNs

To test the respective contributions of spectral and temporal information we use two modified CNNs that collapse one of the dimensions. CNN-T removes the spectral dimension and quantises the temporal dimension into a variable number of bins. CNN-F swaps the axes, removing the temporal dimension and quantising the spectral dimension.

While we name these networks differently, the CNN architecture remains unchanged for a fair comparison. Instead of changing the architecture, we add input filtering. The collapsed axis is reduced to a single averaged profile across all positions and the remaining resolved axis is quantised to *n* contiguous blocks.

The quantised data is then fed into the embedder CNN described in the previous section.

Let *S* ∈ ℝ^64*×*256^ be a standardised clip. Denote adaptive average pooling of a 1-D signal to *n* bins (contiguous block-averaging) as ↓_*n*_ (·) and nearest-neighbour upsampling to length *L* (piecewise constant) as ↑_*L*_ (·).

For a resolved axis with *n* bins:

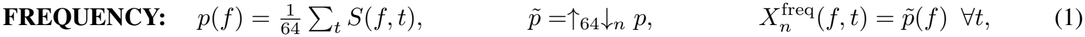

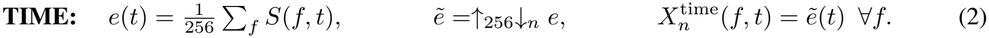

*n* is swept over {1, 2, 4, 8, 16, 32, 64} on each resolved axis. Because the input is per-clip z-scored, the quantised input is constant at *n* = 1, so that the classifier is at chance by construction (AUC 0.5).

#### 3.3.3 Training

All nets are trained using Adam (learning rate 1e-3, weight-decay 1e-4), cosine-annealing LR, batch 64, class-weighted cross-entropy (class_weight balanced) with label smoothing 0.05, SpecAugment (2 frequency masks up to 8 bins, 2 time masks up to 40 frames), early stopping on validation balanced accuracy (patience 20).

### 3.4 Synthetic “calls”

We use synthetic data to test how hard it is for a CNN to learn temporal and spectral features at the same time. Synthetic data is necessary because we must be able to control the importance of the respective dimension.

We generate synthetic “calls” that are identifiable by two properties: a frequency centre (spectral), and an amplitude modulation frequency (temporal). We generate *N* = *G*_*f*_ × *G*_*m*_ = 4 × 4 = 16 synthetic “individuals” on a grid. Individual id maps to two integer traits *a* = ⌊id*/G*_*m*_⌋ and *b* = id mod *G*_*m*_, with *a, b* ∈ {0, 1, 2, 3}. For each individual the *frequency centre c*_0_ (in mel bins, out of 64) and the *amplitude-modulation (AM) rate ν* (in Hz) are:

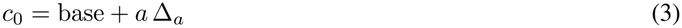

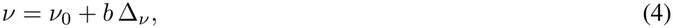

where base = 14, Δ_*a*_ = 12, *l*_*b*_ = 3, *ν*_0_ = 2, Δ_*ν*_ = 2. As the frequency centre is driven by *a* and the AM rate by *b*, successful classification requires the classifier to take both properties into account.

Each synthetic audio clip is rendered from these parameters with stochastic variation as a synthetic 64 × 256 log-mel-spectrogram and used for classification. Full details of the clip rendering are given in Appendix B.

## 4 Results

### 4.1 xAI

We aim to learn about the features relevant to acoustic individuality by inspecting the workings of an AIID recogniser with standard xAI methods, such as SHAP (Lundberg and Lee, 2017) or Gradcam (Selvaraju et al., 2017). Given our eventual goal to build a specialised classifier based on these target-specific features, this may appear like a chicken and egg problem. If we can use xAI to understand the required features, why not simply let the AI do the whole job? The answer is that the AI is most useful as a component in a human-in-the loop approach. It can support the identification of some aspects but not of all and it cannot do so alone, at least not yet with very limited training data.

#### 4.1.1 SHAP

Methods like SHAP or Gradcam attribute importance to individual input elements (here: pixels in the spectrogram). What can this tell us about the use of these features? Figure 3 shows the smoothed SHAP attribution diagram (*σ* = 1, 200 samples)^3^ computed on the logit of each clip’s true class for a classifier trained on the unmodified dataset. Yellow signifies input areas of high importance.

**Figure 3:**
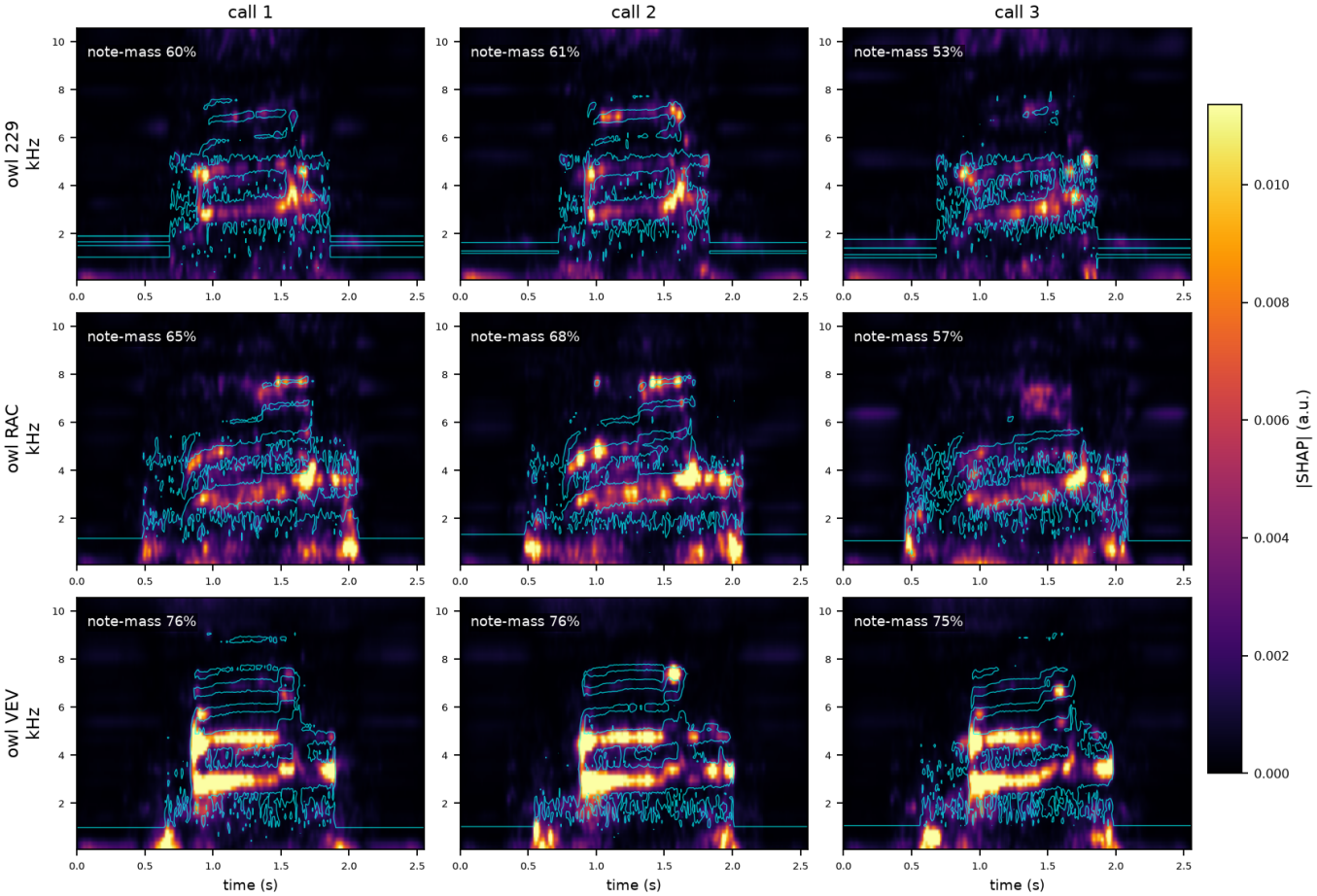
SHAP attribution for the input samples in Figure 2, unpooled CNN. Magnitude only, Gaussian 2-D blur (*σ* = 1 pixel, 10 ms/1 Mel-band) applied for clearer visualisation - see Appendix C.1 for the raw SHAP diagram.

Most of the attribution (i.e. the important regions) sits squarely on the notes but it is noteworthy that the CNN picks very specific points in the notes and not the whole note structure. This could either be the result of these points being particularly important or simply relate to overfitting.^4^

Bioacoustic classifiers must be designed to be insensitive to where in time a call starts. Recognisers are thus usually trained to be translation-invariant in the temporal dimension, either implicitly (by pooling in the temporal dimension) or explicitly (by using time-shift augmentation).

This reveals a fundamental problem with using SHAP and related techniques to extract knowledge about the temporal structure of a call. Translation invariance is problematic for these methods, since they are designed to assign importance to a specific region of the input space. If the recogniser is invariant in one dimension, a SHAP-like method cannot distinguish importance along that dimension. We illustrate this by showing how time-pooling and time-shift augmentation impact on SHAP attribution.

After apply time-shift augmentation (±25%) to the training data, the SHAP attribution starts to even out along the temporal dimension (Figure 4, most clearly visible for Owl-RAC and Owl-229). The effect is almost identical when applying time-pooling instead (see Appendix C.2 for details and plots).

**Figure 4:**
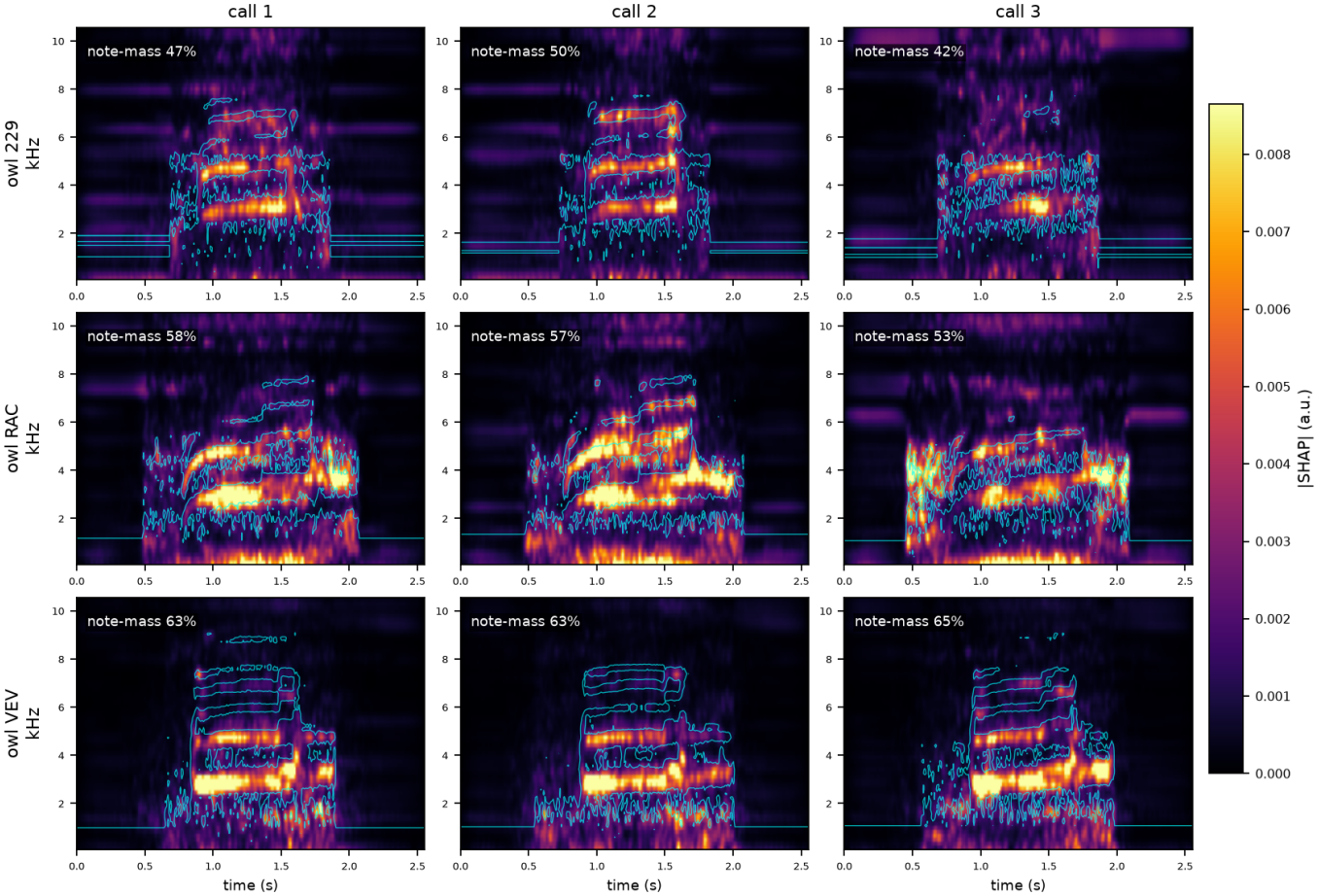
SHAP attribution for the input samples in Figure 2, unpooled CNN, time-shift augmentation. Magnitude only, 200 samples, Gaussian 2-D blur (*σ* = 1 pixel, 10 ms/1 Mel-band) applied for clearer visualisation - see appendix for the raw SHAP diagram.

However, in both cases SHAP successfully identifies the relevant frequency ranges. The SHAP summary statistics in Figure 5 clearly shows that this attribution does indeed relate to true acoustic individuality and an individual-stable signature:^5^. The attribution is concentrated on the notes for all individuals and it is highly correlated within the calls of an individual but uncorrelated across individuals.^6^

**Figure 5:**
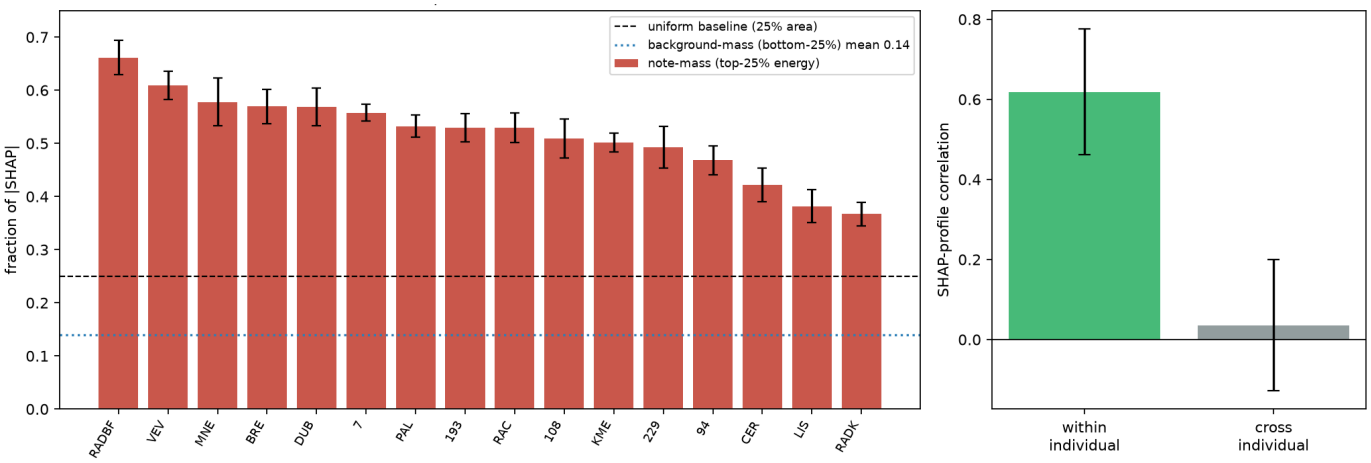
Summary statistics of the SHAP attribution for all individuals, unpooled CNN, time-shift augmentation

#### 4.1.2 Time versus Frequency Domain

SHAP-like techniques alone can thus help us decide which spectral features are important but not whether the temporal dimension must be taken into account. Clearly, we need other means to identify whether just the spectral features (identified by SHAP), just the temporal structure, or a combination of both carry sufficient information to perform reliable AIID.

We resort to an ablation study that contrasts different classifier versions that are only sensitive to one of these dimensions. Both CNNs take the same log-mel spectrograms as input. The first one is CNN-T, a 1d-CNN that completely collapses the spectral dimension and pools the temporal dimension into a variable number of bins. The second is CNN-F which works in the same way but swaps the axes, collapsing the temporal dimension and pooling the spectral dimension (both by average pooling). Their architecture details are described in Section 3. We analyse the influence of the respective dimension by inspecting how the AUC depends on the resolution of the remaining dimension (number of bins). The results shown in Figure 6 are clear: both dimensions matter and and appear to carry similar amounts of information.^7^

**Figure 6:**
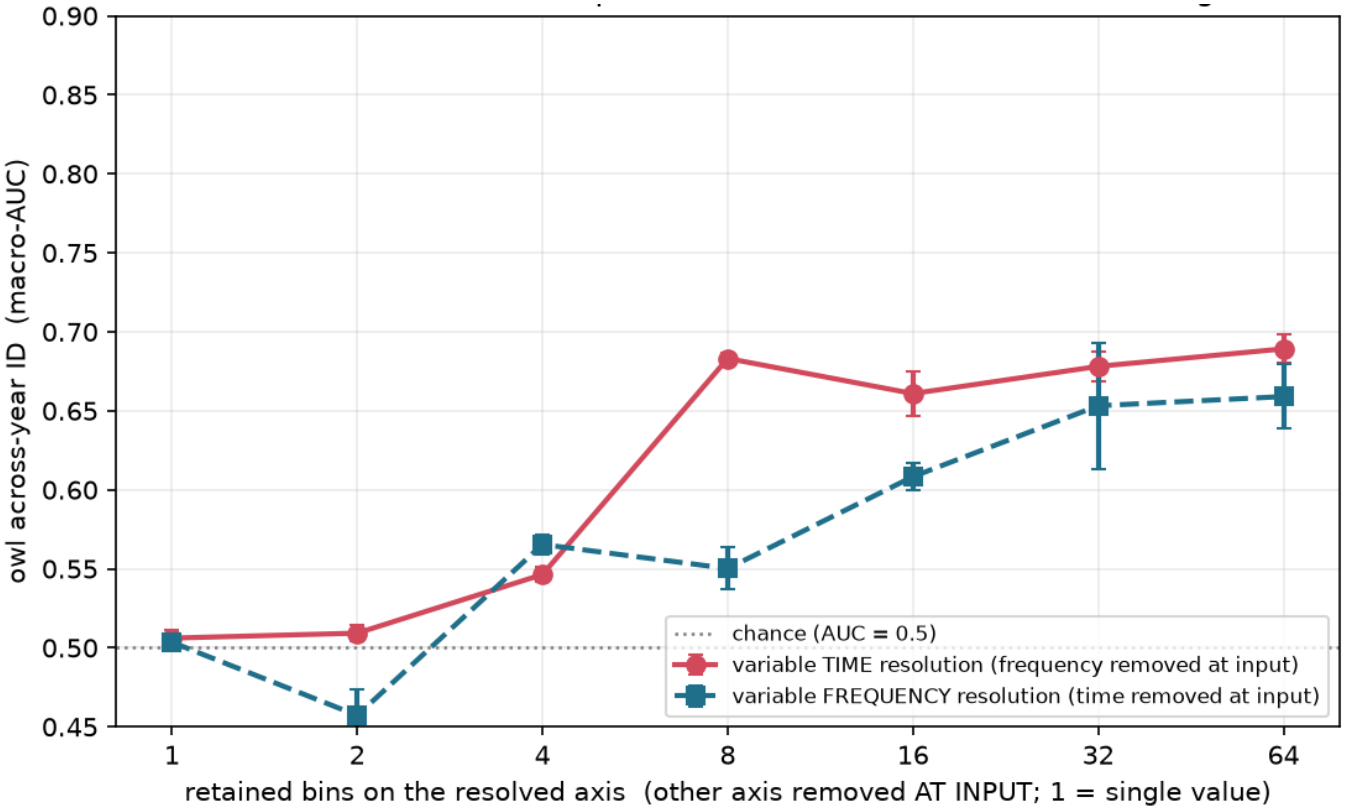
Resolution sweep for temporal and spectral dimension. Both dimensions matter and appear to carry similar amounts of information.

### 4.2 Returning to first principles: surfacing the temporal structure

The ablation experiment has shown that the temporal dimension carries individual information but we have not learned *how* this information is encoded. We now switch to the second approach, turning to the biological literature about animal vocalisations. Theunissen and Elie (2014) and Singh and Theunissen (2003) explain some of the most important fundamental principles governing natural sounds. These are rooted in the physics and neural processing of the auditory system.

Natural sounds, in general, are low-passed, showing most of their modulation energy for low temporal and spectral modulations. Perceptually important characteristics, in particular the power spectrum of the temporal envelope, generally follow a power law. Most interestingly, the modulation power spectrum, which is essentially the 2d spectrogram of the standard spectrogram that we are used to, shows a universal shape for animal voices (for details of its calculation see Singh and Theunissen (2003)).

We cannot review all properties revealed in this earlier research and encourage the reader to study these papers separately. The important upshot for building a physics (or anatomy)-informed recogniser, however, are simple: rich information is provided (1) by the modulation spectrum of the temporal envelope (per frequency or mel band) and (2) by the autocorrelation of the envelope, which captures periodicity and pulse space. As a practical benefit, these are translation-invariant in the temporal dimension, which significantly simplifies recogniser construction.

To confirm whether the modulation spectrum encodes individuality in little owls we look at inter-individual variance. Figure 7 shows that the strongest inter-individual differences are found at about 0.8 Hz amplitude modulation (rhythm) and about 270 mS lag (note spacing and periodicity). This is entirely consistent with the the literature, which directs the focus to low frequency amplitude modulation of frequencies between 560 Hz and 1200 Hz and confirms a note spacing of 264 ± 38 ms (Theunissen and Elie, 2014; Verboom, 2009). Resolving the autocorrelation per individual (right panel) shows clear individual signatures.

**Figure 7:**
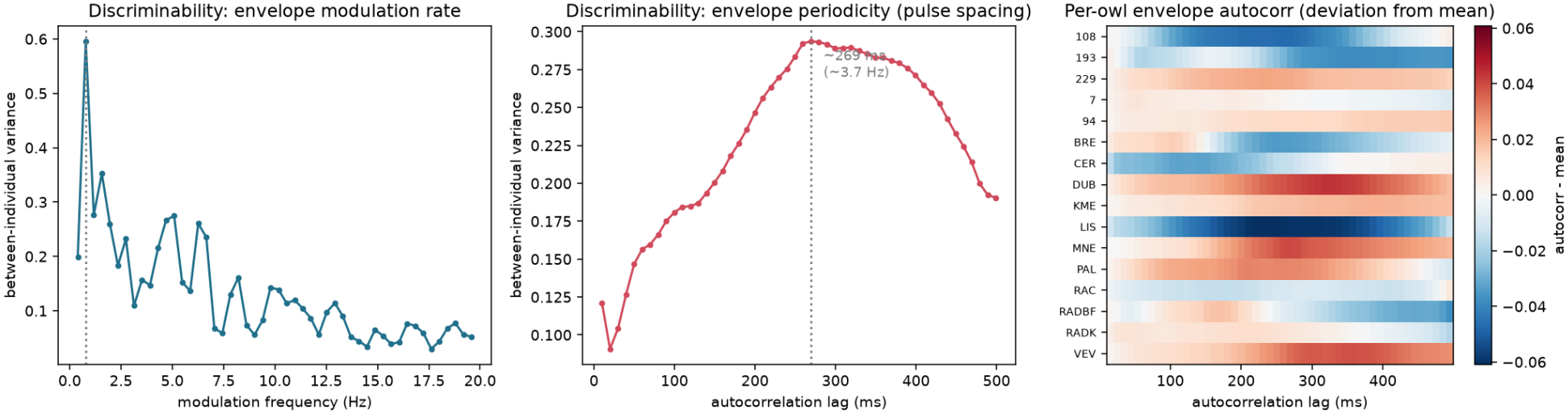
Inter-individual differences of modulation and autocorrelation.

### 4.3 An “interpretable-by-construction” model interpreted by SHAP

We proceed by training a model based on the modulation spectrum. As this is a spectrogram of a spectrogram (see Appendix D), the input data is structurally the same as the spectrogram itself, so we can simply retrain the same CNN architecture on the modulation power spectrogram. The thus trained classifier reaches an AUC of 0.804, a marginally higher performance compared to being trained directly on the log-mel spectrogram (0.766).

The most important difference between trying to discover features from the log-mel spectrogram and the modulation spectrum is, however, that approaching the problem with domain knowledge has enabled us to design a model that is “interpretable by construction” in two senses: Firstly, it is directly meaningful to a human expert so that salient features can be expressed in plain English; secondly, the representation is translation-invariant in the temporal dimension so that even region-based techniques like SHAP can now be used to derive meaningful information about what a model learns. We thus apply SHAP to a CNN working on the full 64 × 64 modulation spectrum (Figure 8). The SHAP output is now easily and clearly interpreted: The model learned that the most distinguishing aspects of the sounds are a low modulation frequency (the 0.8 Hz from above) in the lower mel bands (15-20), consistent with the literature.

**Figure 8:**
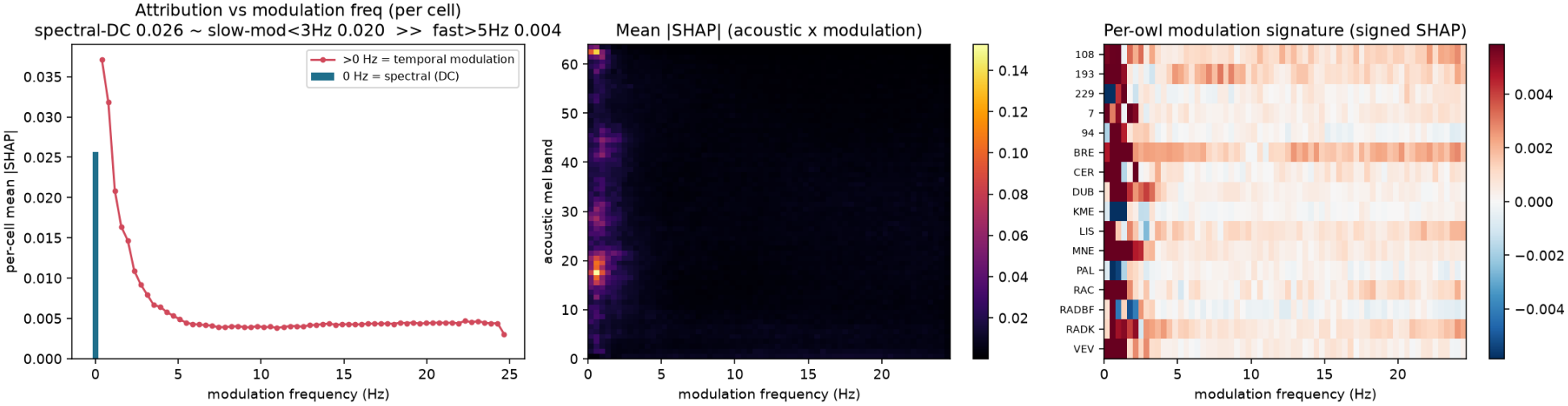
Modulation signatures carry individuality and reside in a small region of the input space.

### 4.4 Bespoke recogniser: choice of features and classifier

Armed with the knowledge that the discriminative features reside in the slow amplitude modulation of certain bands of the frequency spectrum, we can build a simplified classifier from these and skip feature learning all together.

Our endgoal is a simple lightweight classifier that remains explainable and requires little computational resources. Being able to dispense with learning for the feature extraction, the next logical question to ask is whether the classification stage still requires a neural network or whether we can also switch to a simpler classification method. We answer this with an ablation study comparing logistic regression, SVMs, and Random Forests as classifiers with the CNN.

An important question that we have not yet addressed is whether the frequency spectrum and the modulation spectrum provide complementary information, enriching each other, or whether they are largely redundant.

We answer this by extending the ablation study with a second dimension which contrasts using both as input with using either of them (Table 3). To avoid any temporal (and thus modulation) information leaking into the pure spectral information, we time-pool the spectrum. Accordingly, our frequency features are a 128-dimensional vector with temporal mean and standard deviation for each of the 64 mel bands of the spectrogram. The full modulation spectrum is a 64 × 64 matrix with the same 64 mel bands and 64 bins for the AM axis.

**Table 2.** CNN architecture block-level summary. Output shape is frequency × time.

| Stage | Channels | Output (*F* × *T*) |
|---|---|---|
| Input | 1 | 64 × 256 |
| Block 1 | 1 → 32 | 32 × 128 |
| Block 2 | 32 → 64 | 16 × 64 |
| Block 3 | 64 → 128 | 8 × 32 |
| Block 4 | 128 → 128 | 4 × 16 |
| AdaptiveAvgPool (time) | 128 | 4 × 1 |
| Flatten (embedding) | – | 512 |
| Head (2 FC) | – | 16 logits |

**Table 3.** Little-owl across-year individual ID (macro-AUC) by method and input representation. Dashes mark combinations that were not evaluated.

| Method | Raw<br>spectrogram | Frequency<br>spectrum | Modulation spec.<br>(incl. 0 Hz) | Modulation spec.<br>(DC-removed) | Frequency<br>+ Modulation |
|---|---|---|---|---|---|
| Linear (logistic reg.) | – | 0.845 | 0.871 | 0.875 | 0.869 |
| SVM (linear) | – | 0.842 | 0.869 | 0.871 | 0.866 |
| SVM (RBF) | – | 0.804 | 0.848 | 0.851 | 0.842 |
| Random Forest | – | 0.818 | 0.875 | **0.893** | 0.875<sup>3</sup> |
| CNN | 0.766 | – | 0.804<sup>2</sup> | – | – |

<sup>1</sup> translation-invariant envelope modulation + autocorrelation features (coarser temporal representation; not directly comparable to the per-band modulation spectrum). <sup>2</sup> modulation-spectrogram CNN (translation-invariant by construction). <sup>3</sup> concatenated spectral + per-band modulation features, DC removed, RF combined =0.859.

The results in Table 3 are clear:

1. CNN: In this low data regime, the deep network fails to discover the relevant features from the spectrogram by itself and underperforms. Even given the modulation spectrum directly, it does not reach the performance of the other classifiers. A direct comparison with the extensively pre-trained and much larger BirdNet is in order. Using a 2-layer fully connected classifier, even this only draws even with the performance of the modulation-spectrum random forest (across-year macro-AUC 0.883 ± 0.010).
2. Classifiers: Random forests outperform all other methods on modulation, including the CNN, closely followed by the linear methods. No neural network is needed.
3. Features: Modulation contains more information than the frequency spectrum alone. Combining both features does not improve the performance.

The redundancy between spectral and modulation profile is structural: The frequency bands that carry the call’s main energy (spectral profile) are the same bands whose envelope modulates most strongly over the call (modulation profile), so the two representations must inevitably co-vary. In fact, only the modulated bands matter. Removing the 0 Hz band (DC) from the modulation spectrum (i.e. the frequency spectrum of unmodulated bands) strengthens the classification further and the strongest performance overall is reached by a random forest classifier using only the “active” modulation spectrum above 0 Hz.

Since we are not only interested in explainable classifiers but also in efficiency and compactness, we analyse the impact of reducing the input representation on performance (Table 4). We start from the random forest with the full modulation spectrum as a baseline and compare it to truncating to the first 16 AM bands (but leaving the mel bands unchanged), average pooling the mel bands down to 16, combining truncating and average pooling, and two region truncations that can be read off from the SHAP values in Figure 8. The results show that truncating to the first 16 AM bands comes almost for free and mel pooling only imposes a small performance penalty. Combining both reduces the input dimensionality by 95%. Further drastic savings can be achieved truncating the input to the region of importance identified by SHAP and we achieve a reduction of 99% and 98% for an AUC penalty of 0.054 and 0.046, respectively.

**Table 4.**
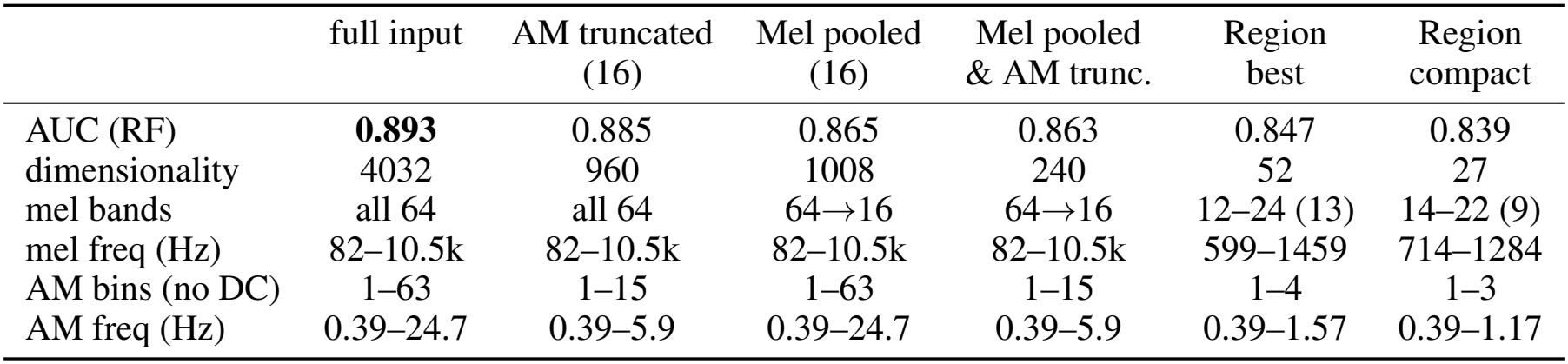
Owl individual ID, Random Forest on the DC-removed modulation spectrum (macro-OVR AUC, 16 birds, chance 0.062) under progressive feature-space reduction; columns ordered by descending AUC.

#### 4.4.1 Generalisation

An embedder for individual identification that does not require training with individual-level data is already useful if it only works for a single species. However, since we based its development mostly on general principles of bird vocalisations, one may hope that it should generalise to at least some other species, which would increase its utility manifold.

We test our recogniser for the other species from Stowell et al. (2019). It is important to note that these datasets contain multiple recording sessions for each individual across different sessions that span multiple years. Thus, these sets honestly test the identification of individual acoustic signatures rather than being confounded by acoustic properties of a particular recording session or channel. Table 5 confirms that the approach transfers. We report two figures for our approach: One using centered calls as described in Section 3, the other one not centered, simply truncating after the first 128 frames. While call centering is normally useful, it hurts the pipit recognition. This is likely because the tree pipit’s song is a long, extended series of elements; the centering locks onto the loudest segment, and this may not be effective for this song. The starts of the song may give a better signal.

**Table 5.** Cross-species individual recognition compared with Stowell et al. (2019).

|  |  |  | AUC (across years) |  |  |
|  |  |  | Ours |  | (Stowell et al., 2019) |
| Species | #Individuals | Chance | centered | uncentered |  |
|---|---|---|---|---|---|
| Little owl | 16 | 0.062 | **0.893** | 0.817 | 0.85 |
| Chiffchaff | 10 | 0.100 | **0.640** | 0.582 | 0.59 |
| Pipit | 10 | 0.100 | 0.718 | 0.781 | **0.83** |

**Table 6.**
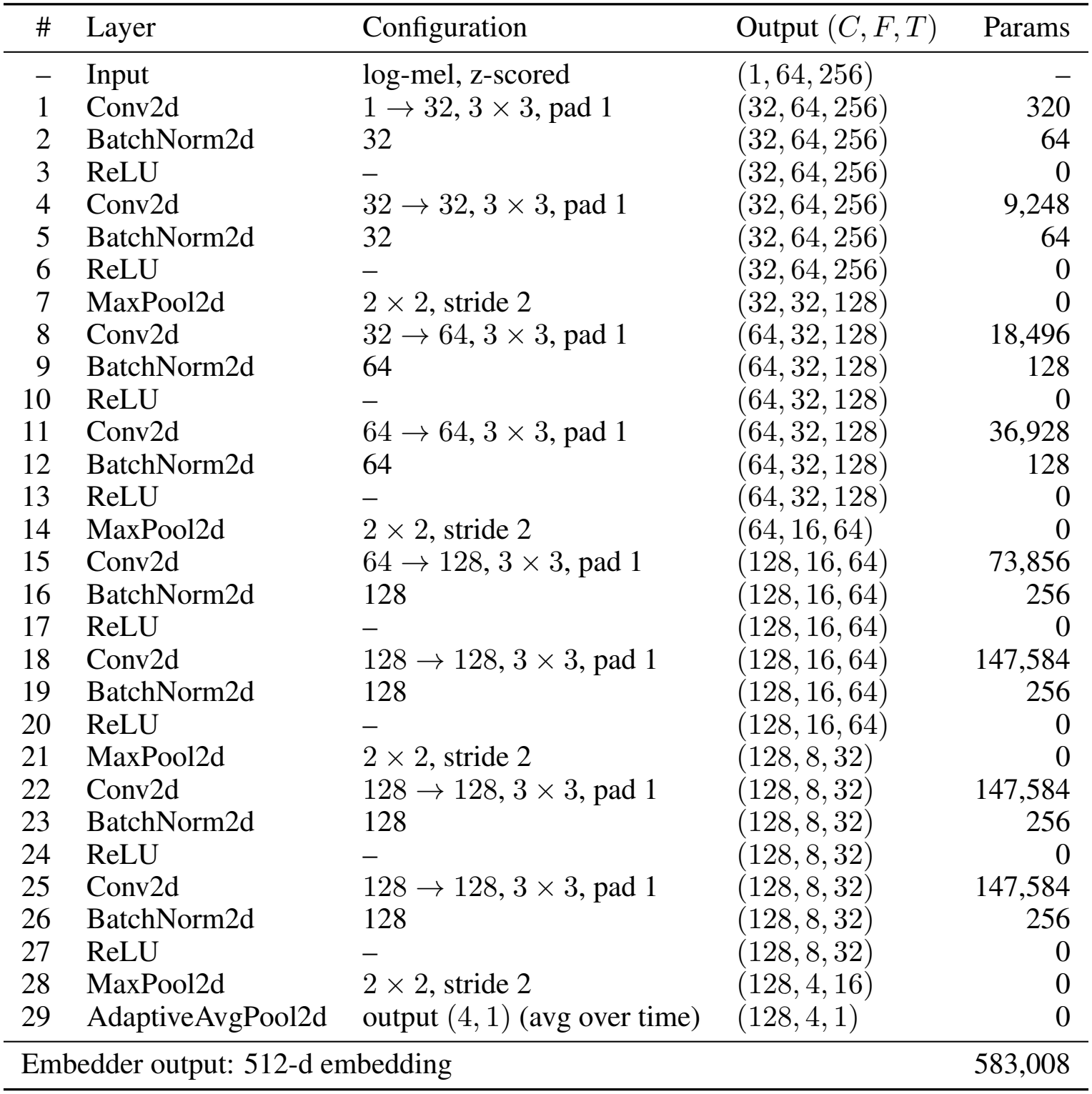
Feature embedder CNN working on log-mel spectrograms.

**Table 7.**
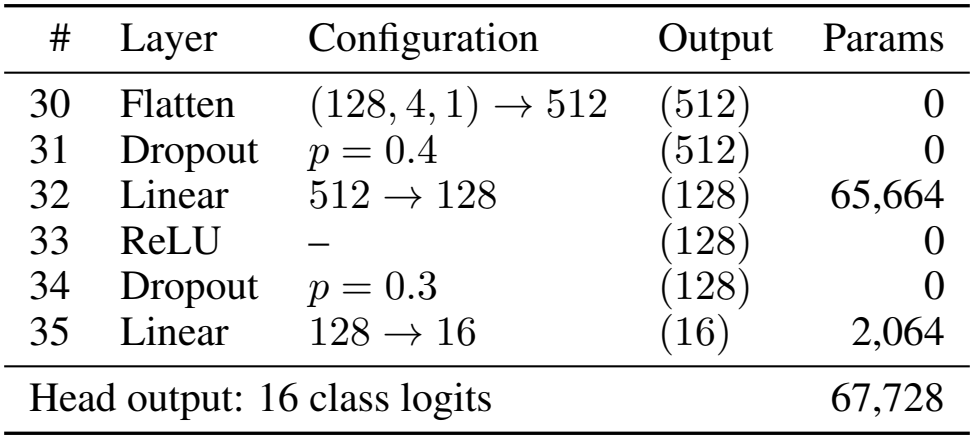
Classifier head working on the 512-d embedding from Table 6.

While the fundamental feature embedding generalises reasonably well, there remains fine-tuning to be done for each species to obtain optimal performance (windowing, frequency bands, etc.).

#### 4.4.2 Data efficiency: Learning temporal features from scratch

Our feature embedder does not require any training at all but if classification is the target task, we still need some training for the random forest.^8^ The question arises whether the need for labelled training data has actually been reduced. The low performance of the CNN in our experiments (Table 3) already hinted at this and the present section provides a systematic confirmation.

We generate synthetic acoustic “calls” that are identifiable by two properties: a spectral component, specified as a frequency center, and a temporal component, specified as a modulation frequency. Both properties must be taken into account for a successful classification. See Section 3 for the details of the data set structure.

We compare the performance of a CNN that works on mel-spectrograms generated from these parameters (see Appendix B for details of the spectrogram synthesis) with that of a random forest that receives the corresponding modulation spectrum. As a baseline we also provide the performance of a random forest that receives only the time-pooled spectrum as input, i.e. it has no access to temporal information. This baseline performs poorly by design; it serves to establish what performance can be reached without taking temporal information into account.

Figure 9 summarises the results: the CNN can indeed learn to take the temporal information into account to reach full performance. The modulation-spectrum RF reaches full performance with only 3 samples per class and the CNN requires 8 samples per class if each synthetic individual maps to a single cluster. However, the discrepancy quickly increases as the complexity of the data grows. We induce complexity by varying the number of modes per class. For a higher number of modes, the performance of both methods now starts below the baseline. The RF learns significantly faster from fewer samples and, while both methods eventually still achieve perfect classification, the CNN requires 40-fold more samples to match the RF performance.

**Figure 9.**
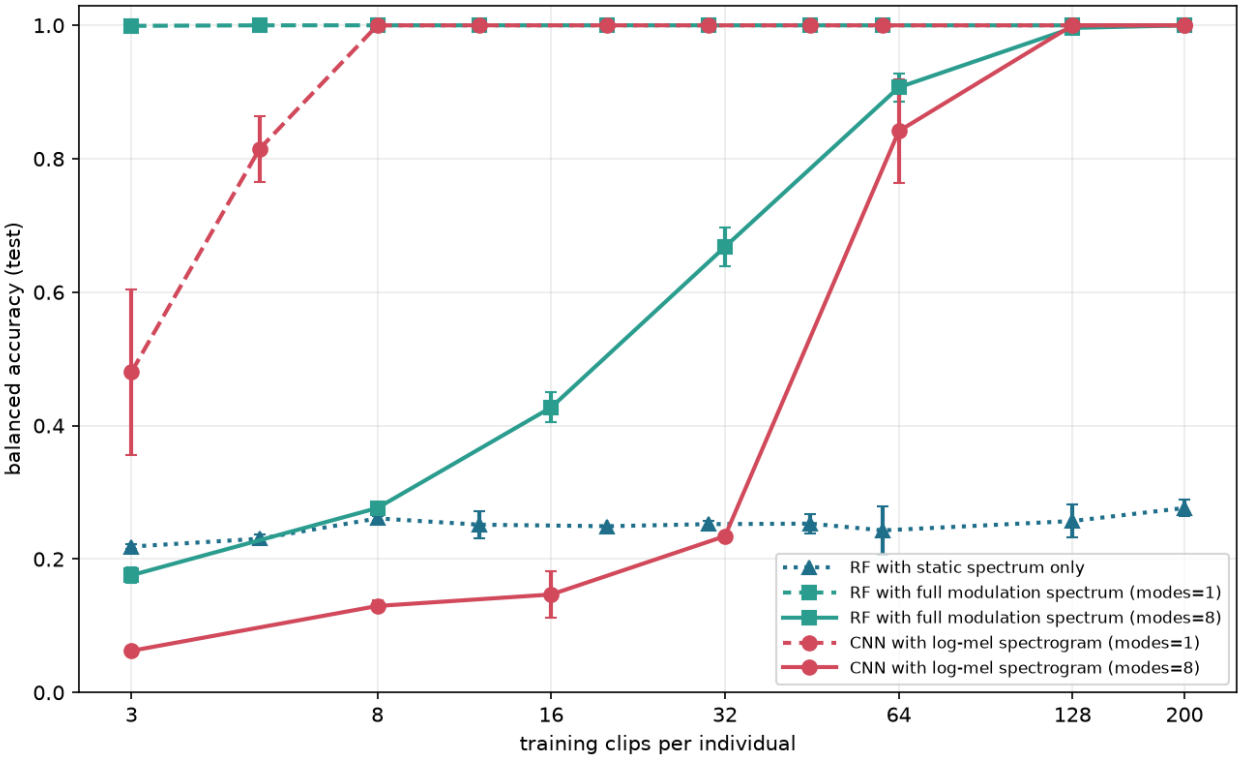
A random forest with tailored features requires significantly fewer samples than a CNN trained on log-mel spectrograms to reach the same performance. The CNN underperforms in the low sample regime. The discrepancy increases with task difficulty (number of modes per class).

While sample sizes are moderate for this simple synthetic data, such an increase could be a prohibitive penalty in any real-world application.

This confirms that the CNN can in principle learn the temporal information from raw data given sufficiently many samples but that it may not be able to do so if not enough labelled samples are available. In such cases it may only learn other features that are simpler to discover but do not allow complete classification, such as the spectral information, while a handcrafted embedder that lifts the relevant features explicitly may afford us much better classification.

## 5 Zero-shot re-identification: Dispensing with learning altogether

The fact that our classifier shows good accuracy without requiring any training for the feature embedder implies that we should be able to perform re-identification without needing any labelled training data at all. The following experiments confirm this.

We use the embedder as described above. Instead of classifying, we perform nearest neighbour search to check whether two vocalisations originate from the same individual. Let the first observed vocalisation be the anchor. A second observation is deemed to originate from the same individual if the anchor is its nearest neighbour by cosine distance in the embedding space. Leave-one-out testing across the whole little owl dataset confirms the potential of this approach for re-identification.

In practice, we will, of course not have all calls available at the start. New calls augment the dataset and must be classified as they as they are captured. We simulate this situation with a test in which we initially enrol *n* calls per individual, memorizing only their embedding without any labelling, and subsequently associate all new calls to one of these seed calls via a cosine-nearest neighbour search. We obtain an accuracy of 0.913 (0.903 balanced) for *n* = 10 (see Figure 10 for the confusion matrix). Even with a single seed call (*n* = 1) we still reach 0.706 accuracy (0.714 balanced) for chance level 0.062 and this accuracy climbs very rapidly reaching almost 0.9 at *n* = 5 (Figure 11).

**Figure 10:**
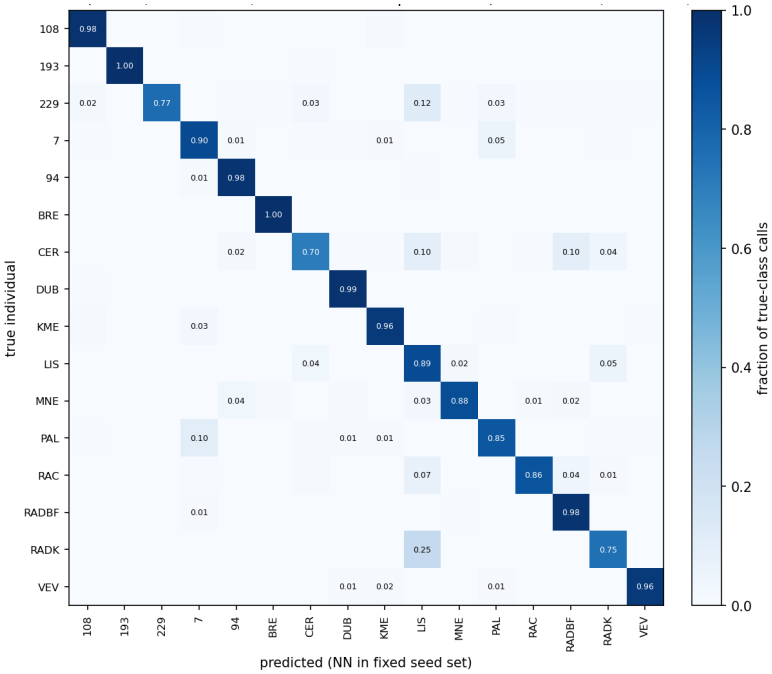
Re-identification after seeding with unlabelled call data using nearest-neighbour with cosine distance.

**Figure 11:**
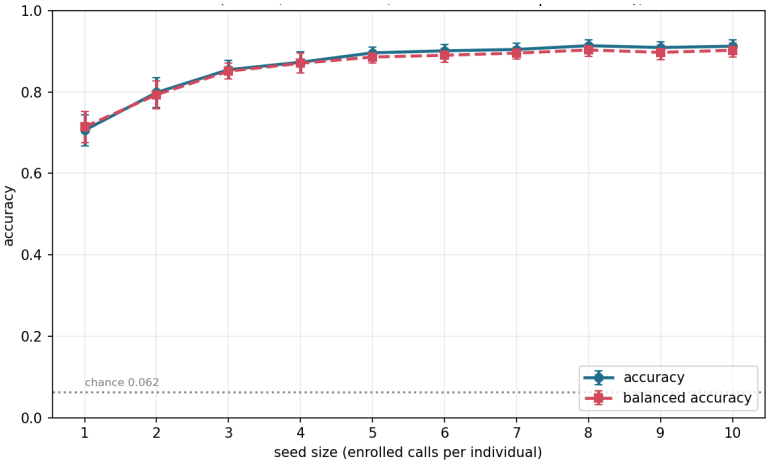
Sensitivity of re-identification to the size of the intial enrolment.

A perfectly balanced scenario with exactly 10 seed calls per individual may be criticised as unrealistic. We perform a more realistic test by uniformly sampling 160 seed calls from the total set (i.e. the expectation is still 10 calls per individual for the 16 individuals). Averaging over 200 random seed sets, we still obtain 0.901 accuracy (balanced 0.892).

Re-identification of individuals is the core ingredient of any mark-recapture method. The experiments described prove that the proposed method provides a viable basis for completely non-invasive capture-recapture that requires no labelling effort.

## 6 Discussion

Working only from general bio-physical principles of animal vocalisations and using a human-in-the-loop xAI approach we have recovered what is known about little owl vocalisations in the literature. We have then refined this knowledge to identify what characterises vocal individuality in little owls. While there is knowledge on the *function* of vocal individuality in little owls (Hardouin et al., 2006; Madhavan et al., 2025), to the best of our knowledge there is no literature on the *physical aspects* of their vocalisations’ individual differences. Importantly, no literature on the characteristics of specifically little owl vocalisations was required, since our approach rediscovered them independently just from the data and general knowledge of animal vocalisations. Verboom (2009) was used only to check for consistency. This means that the proposed workflow could have been used for species whose vocal characteristics are completely unknown.

Based on the knowledge of what makes vocal individuality in this species, we have then hand-crafted a feature embedder and combined it with a simple standard classifier to obtain a high-performing AIID method.

The proposed method (marginally) outperforms previously published methods in an honest test of true vocal individuality that spans recording session across different years for every individual (Table 3).

The paper that originally published these cross-year datsets (Stowell et al., 2019) evaluated the use of a random forest classifier for the individual level and reported an AUC of 0.79 when applying it to the raw mel spectrogram and an AUC of 0.85 when applying extensive adversarial augmentation and a feature transformation learned in unsupervised training beforehand. Our AUC of 0.893 outperforms this by only by a slim margin and just like our approach, theirs requires no labelling effort.

However, there are a number of significant advantages that make this approach worthwhile from a practical perspective:

- Firstly and most importantly, it results in a classifier that is fully explainable in terms meaningful to an ecologist or an auditory neuroscientist. There are no “magic” features hidden in the embedding space.
- Secondly, the computation is significantly more data efficient. The proposed embedder requires no pre-training. This enabled us to perform zero-shot re-identification in Section 5. Even in the low sample regime that is highly relevant for AIID, excellent classification is still possible.
- Thirdly, the classifier is frugal in terms of computational resources, specifically compared to CNN-based methods. No neural network is required at all. This translates into real energy and time savings, meaning that this approach is much more suitable for an implementation on tightly resource-constrained edge devices^9^ that perform long-term autonomous monitoring in the field (Mohaimenuzzaman et al., 2024). The possible reduction of the embedding space to a very low dimensionality means that this embedding could also be used for extreme data compression for storage or communication purposes.

While building a tailored embedder certainly requires more human effort than deep-learning from raw data, it provides us with a solid basis for building high performance individual recognisers even for cryptic species where training data is extremely scarce. This can potentially form the basis to obtain population level data for such species. Furthermore, the feature space generalises to other birds to an appreciable degree, which may amortise some of the effort.

Relying on transfer learning with large-scale pre-trained embedders on the species level, such as BirdNet and Perch, remains a valid alternative for AIID, if sufficient data is available and explainability is not required. This raises the question whether using large-scaled pre-trained embedders in combination with more sophisticated training and fine-tuning paradigms explicitly designed for low-data regimes can overcome data scarcity. Self-supervision has already been shown to be beneficial (Liang et al., 2025) and so has active learning to a lesser degree (Mohaimenuzzaman et al., 2024). Meta-learning (Heggan et al., 2022) is another candidate that we are actively exploring and for which we have seen promising AIID results in our current research.

Having an explainable classifier is a significant benefit in itself. We saw that off-the-shelf xAI methods analysing activation patterns and gradients are unable to generate useful explanations and overcame this hurdle in a human-in-the-loop approach that arrived at an embedder that is explainable by construction. An interesting question is whether “explainable by construction” could be generalised to cover a broader range of signals and vocalisation types. The fundamental shortcoming of SHAP and similar techniques is that they can only designate regions of the input as important but cannot characterise relationships between these regions. Analyzing the interaction between SHAP values (Lundberg et al., 2020; Sundararajan et al., 2020; Zhang et al., 2021) may provide some more insight but as the interaction space grows exponentially this is only tractable for low-order interactions. Unfortunately, *a-priori* it is not clear which features should be included in such a low-order analysis.

A more promising general pathway could be based on visualising self-attention (Hao et al., 2021; Ma et al., 2024; Yeh et al., 2024). Since vision transformers (Dosovitskiy et al., 2021) are now also popular and successful for audio tasks (Gong et al., 2021, 2022), this would appear a logical next step. However, attention-visualisation is notoriously complex, so to be practically feasible, this would require audio-embedding networks with suitably designed attention architectures. We believe this to be a promising direction for future research.

## A CNN architecture

## B Spectrogram rendering of synthetic audio clips

Each synthetic audio clip is rendered with stochastic variation as a 64 × 256 log-mel-spectrogram like image from its characteristic parameters *c*_0_ and *ν*.

For a clip of an individual with characteristic parameters (*c*_0_, *ν*) we draw a small per-clip jitter of the centre and AM rate, *c* = *c*_0_ + *N* (0, 0.3) and *r* = *ν* · *U*(0.97, 1.03), and form:

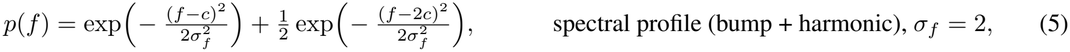

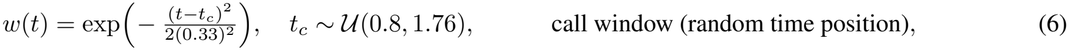

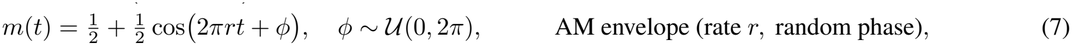

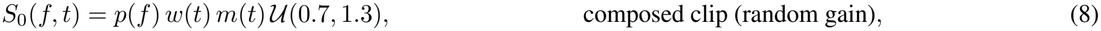

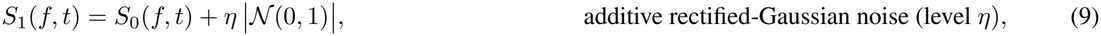

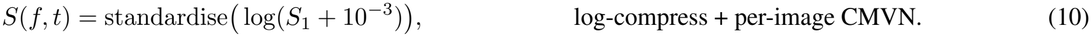

Signal to noise ratio is determined by *η* (default 0.15); the random call position *t*_*c*_ and random phase *ϕ* make the discriminative cue translation- and phase-variable, so a classifier must extract the AM rate, not a fixed template.

## C Further SHAP result details

### C.1 Unpooled CNN

**Figure 12:**
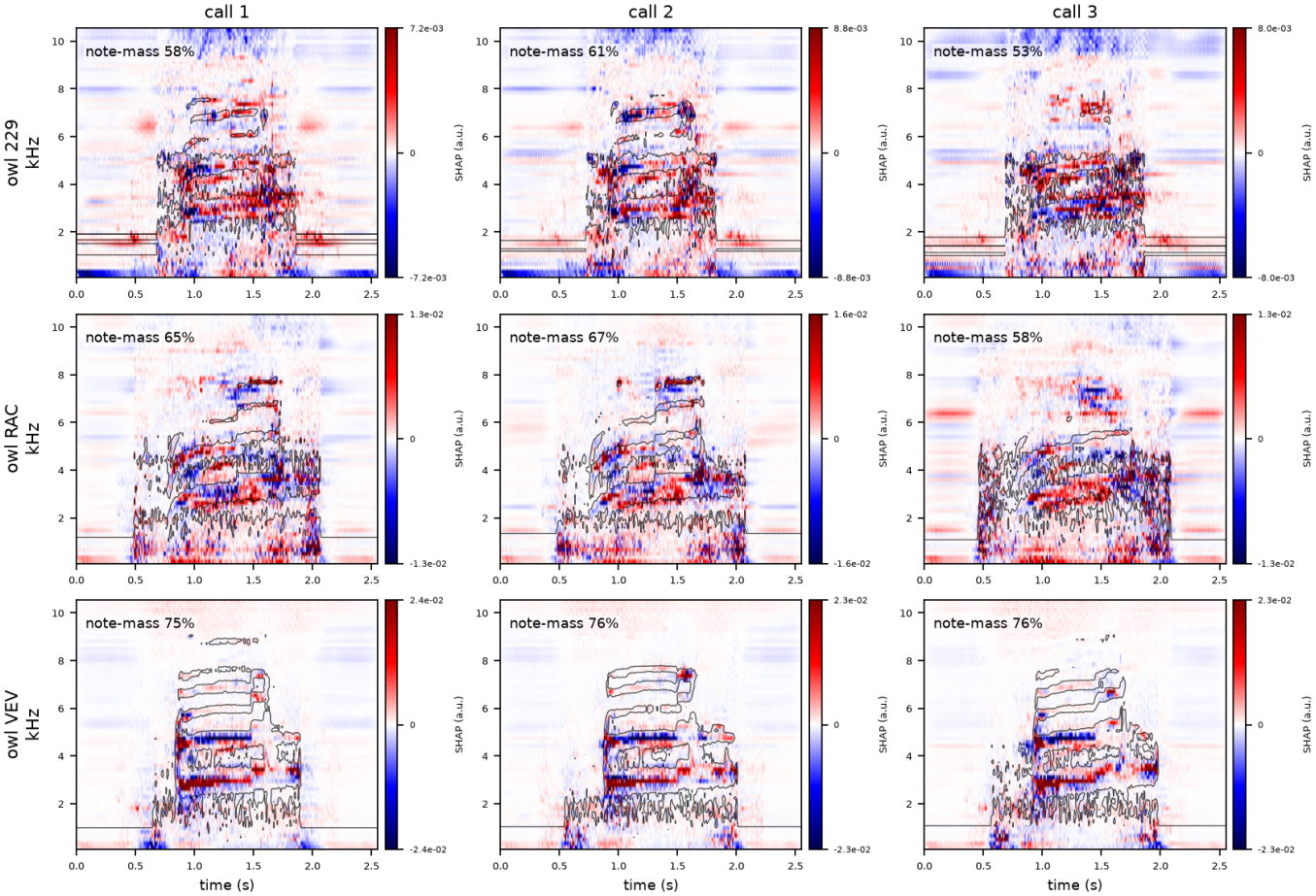
Raw SHAP attribution for the input samples in Figure 2, unpooled CNN, no augmentation.

### C.2 Time-pooled CNN

**Figure 13:**
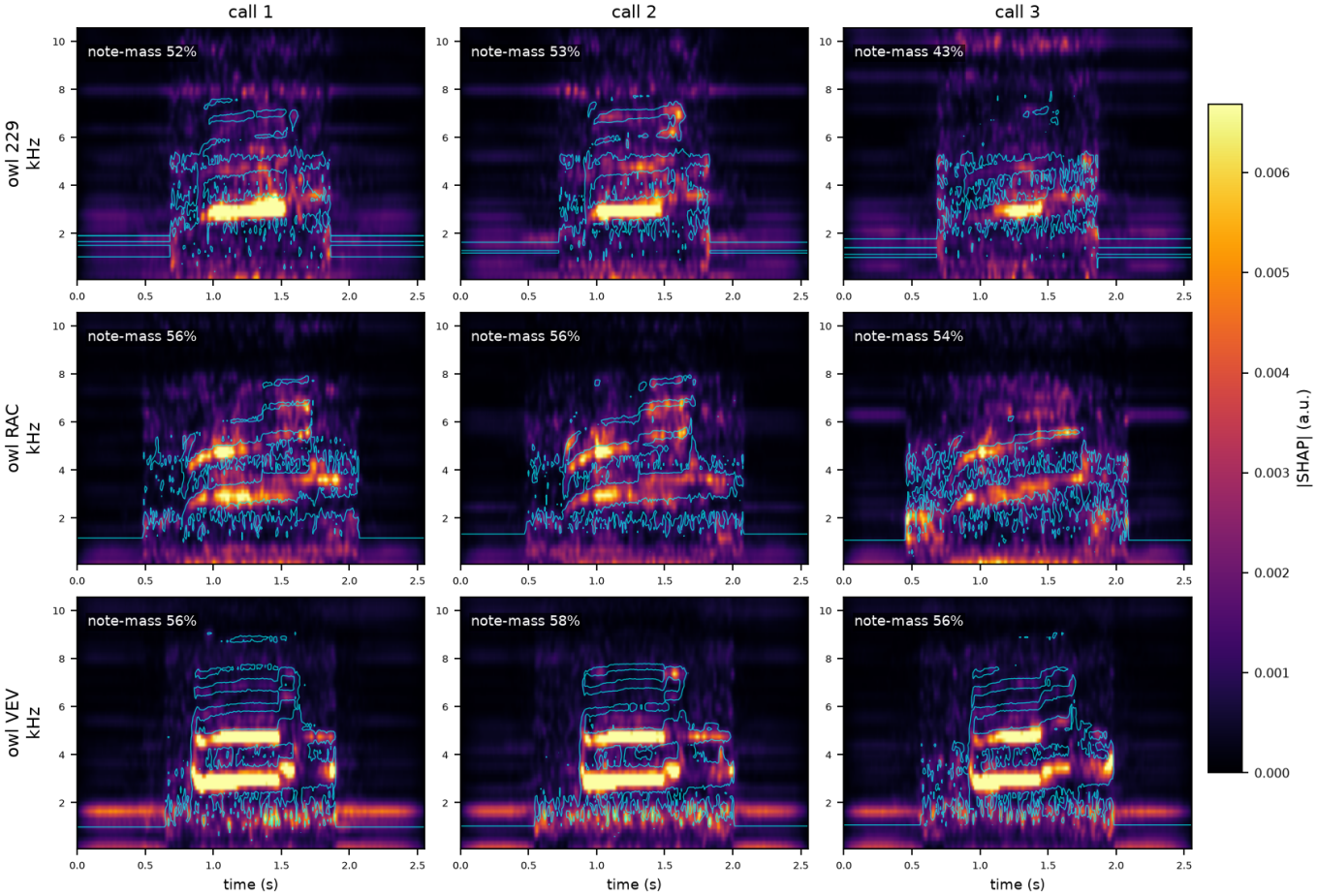
SHAP attribution for the input samples in Figure 2, time-pooled CNN, no augmentation. Magnitude only, 200 samples, Gaussian 2-D blur (*σ* = 1 pixel, 10 ms/1 Mel-band) applied for clearer visualisation.

**Figure 14:**
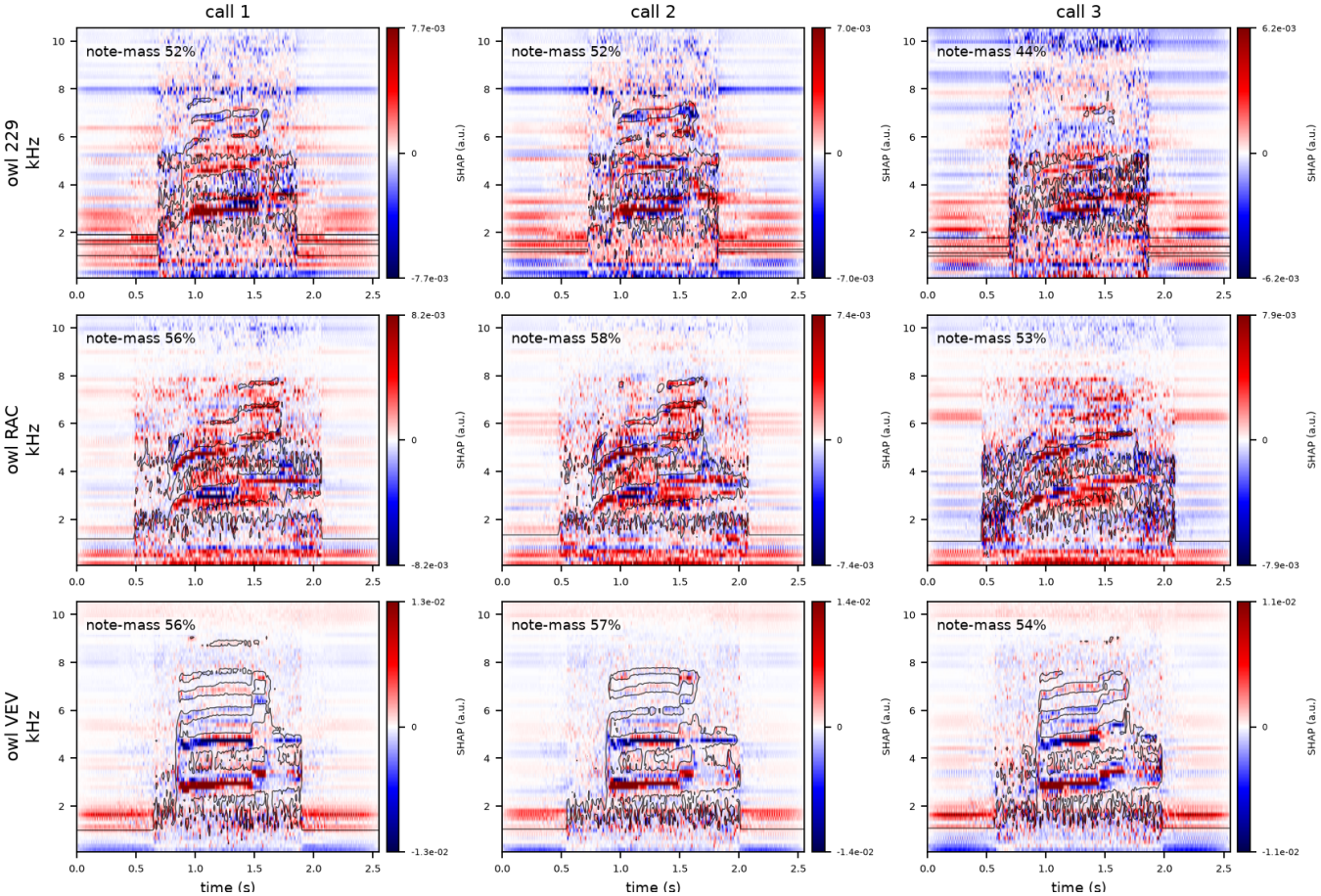
Raw SHAP attribution for the input samples in Figure 2, time-pooled CNN, no augmentation.

**Figure 15:**
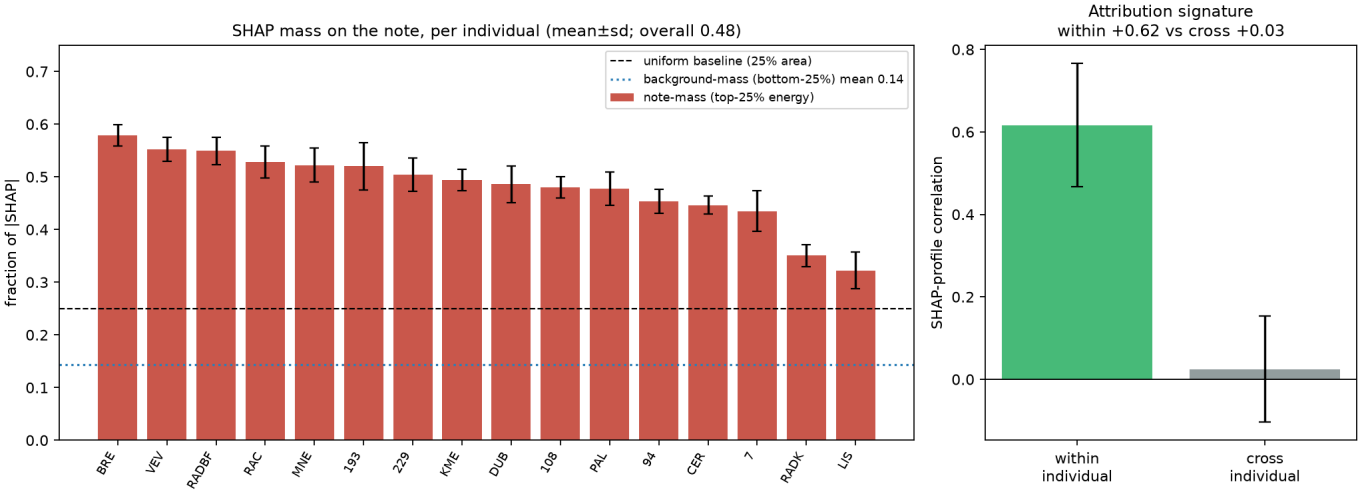
Summary statistics of the SHAP attribution for all individuals, time-pooled CNN, no augmentation

### C.3 CNN with time-shift augmentation

**Figure 16:**
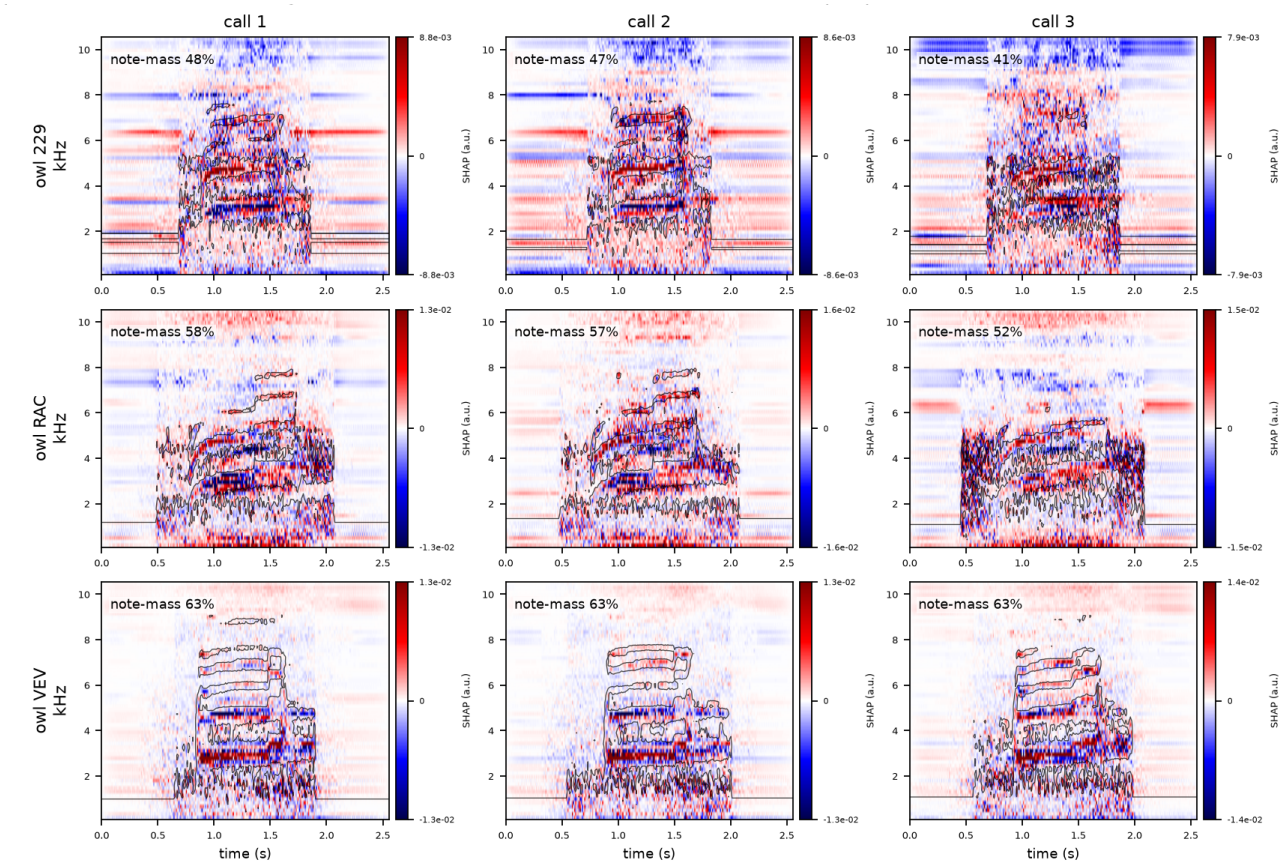
Raw SHAP attribution for the input samples in Figure 2, unpooled CNN with time-shift augmentation.

## D Modulation spectrum versus cepstrum (MFCC)

Both are transformations of a spectrum, or spectra of a spectrum, but work along different dimensions. We start from a spectrogram, which captures energy as a function of frequency and time.

A *cepstrum* is computed *within a single time frame* of the (log, mel-transformed) spectrum and applies a second transform (DCT or DFT) along the *frequency axis*. The result describes the *shape of the spectral envelope at that instant*: formant/resonance structure in the low coefficients, fine harmonic in the high ones. It is fundamentally an instantaneous, timbral descriptor.

A *modulation spectrum* does the opposite: Each frequency band is separately Fourier-transformed along the *time axis*. The result describes *how fast the energy in each band fluctuates*—the rhythm, tempo, trill rate, and amplitude-/frequency-modulation patterns of the sound at that frequency.

Where the cepstrum is oblivious of time and characterises the frequency profile in one moment, the modulation spectrum is oblivious of frequency and characterises the amplitude profile of one frequency band.

## Footnotes

1 e.g. training a model on vocalisations that have been recorded in individual-specific locations may learn to identify the ambient sounds of the locations rather than the actual individual

2 Datasets available at zenodo.org/records/1413495. TSNs obtained from ITIS (2025).

3 The raw, un-smoothed diagram is contained in the Appendix C.1.

4 To demonstrate this point we intentionally allowed the classifier to overfit, which is confirmed by a validation accuracy of 1.0 combined with a balanced test accuracy of only 0.22.

5 Here for the unpooled CNN with time-shift augmentation. The same statistics for the time-pooled CNN is almost indistinguishable; see Appendix C.2

6 The remarkably high correlation stems from our input normalisation that aligns the peak power frames with the window center, approximately centering the call (see Section 3).

7 What this analysis does not tell us is whether the dimensions are independent or correlated and thus whether both are needed. We will return to this question later.

8 Note that this is not the case for some other tasks, such as re-identification (cf. Section 5).

9 FFT, the base computation for spectrogram, is usually performed in DSP hardware on embedded devices

## Notes

### Competing Interest Statement

The authors have declared no competing interest.

